# Bottom-up glycomics of marine sponge polysaccharides reveal key role in early animal tissue organization

**DOI:** 10.64898/2026.12.09.772610

**Authors:** Simone Duran-Nyers, Johanna Leang, Isabelle Nagle, Brooke Kanaczet, Madeline E. Clark, Miguel Martinez, George P. Lisi, Jan Vicente, Rob Toonan, Megan E. Kizer

## Abstract

Anionic polysaccharides organize the extracellular matrix of animals, yet little is known about their structures in the earliest-diverging animal lineages. Sulfated or acidic polysaccharides have been described from only about 24 of ∼9,250 described marine sponge species. Here we extracted anionic polysaccharides from two introduced demosponges that co-occur in Kāneʻohe Bay, Hawaiʻi, and differ in skeletal architecture: *Gelliodes conulosa* and *Mycale grandis*. *G. conulosa* yielded about 110-fold more polysaccharide-containing extract than *M. grandis* and resolved into two populations by weak anion exchange (GC-1 and GC-2). Monosaccharide composition (GC-MS), FTIR, circular dichroism, gel electrophoresis and NMR show that both are glucuronic acid-rich heteropolysaccharides (31-43% GlcA) containing galactose, xylose, mannose and fucose, with little hexosamine, and are therefore distinct from glycosaminoglycans. GC-1 is carboxylate-rich and weakly sulfated, and its NMR spectra identify terminal β-glucuronic acid consistent with β-GlcA-(1→6)-β-Gal side units; GC-2 is more highly sulfated and richer in galactose. Histology shows sulfated polysaccharide co-localized with spongin throughout *G. conulosa*, whose spicules form a loose mesh, but little in *M. grandis*, whose spicules form dense bundles. A draft assembly of the *G. conulosa* genome encodes the enzymes needed to make, transfer, and sulfate glucuronic acid. We propose that anionic polysaccharides act with spongin to support sponge tissue where the spicule skeleton is sparse.

## Introduction

Sponges (phylum Porifera) are key marine animals both ecologically and evolutionarily. Ecologically, as advanced filtration systems, sponges hold key roles in nutrient cycling, remediation, and maintenance.^1, 2^ They also provide ecological niches that serve as structured habitats for other critical marine organisms.^2^ Such a structural role bleeds into their interesting evolutionary location: as one of the earliest-diverging animal lineages,^3^ sponges hold many insights into how animals developed a tightly organized tissue architecture over time. It is this evolutionary trajectory of biomolecular organization that serves as the focus for our work presented here.

The sponge body is comprised of complex structures with true epithelial tissue, a hallmark of metazoans; however, sponges do not have any organs.^4, 5^ The complexity of sponge tissues is further complicated by the presence of requisite, symbiotic microbial communities.^6, 7^ Sponge tissue is supported by a skeleton with both inorganic and organic components. Within the phylum Porifera, the Demospongiae class is characterized by monaxonic, tetraxonic, and/or polyaxonic silica spicules and/or collagen-derived skeletal structures.^8^ The organic compounds found within the sponge skeleton include collagen-derived proteins (spongin),^9, 10^ actin within the spicules,^11^ chitin,^12^ and other complex glycoconjugates. This classification based on spicules and collagen-like structures indicates a potential linkage between spicule organization and organic polymeric materials, which drives species-specific tissue architecture and the resulting physical and material properties of the sponge.

To facilitate early divergence, complex tissue architecture, and robust microbial niches, sponges have been found to contain an abundance of bioactive compounds. Chemical defense agents, polyketides and other small molecules are produced by the sponge as secondary metabolites^13, 14^ or are directly produced by sponge symbionts.^15^ Larger glycoconjugates from other marine organisms show antimicrobial, antiviral, anti-inflammatory, and anti-metastatic activity,^16, 17^ and sponge-derived examples have been explored for similar uses.^18^ While small-molecule sponge compounds have been studied extensively for their pharmacological and medicinal uses, larger sponge compounds that contribute to animal evolution and tissue organization have received far less attention. Here, we tie threads of previous work together to better understand *how* and *why* these large, complex biomolecules are generated.

Numerous studies over the past 30 years have isolated and characterized marine sponge glycopolymers, but from only a few select species.^18, 19^ Of the roughly 9,250 described marine sponge species, only about 24 (≈0.26%) have published sulfated or acidic polysaccharide data, and near-complete structures exist for about five.^20, 21^ This highlights the limited understanding of biomolecular diversity across species and of a putative conserved role in sponges. Still, the work of the last three decades has described sulfated sponge polysaccharides and their role in mediating species-specific cell–cell interactions via carbohydrate-carbohydrate interactions,^22–25^ which enable epithelial-like cell–cell contacts and overall tissue architecture formation.^26^ Vilanova et al. characterized the carbohydrate composition of sulfated polysaccharides from different *Chondrilla* species and even demonstrated how differences in levels of sulfation could serve as a biomarker for species identification.^27^ Despite the difficult nature of these glycoconjugates, it is important to identify and characterize sponge-derived polysaccharides across marine sponge species to better piece together the evolutionary trajectory of sponge tissue organization via carbohydrate-mediated interactions.

We hypothesized that sponge sulfated polysaccharides (SSPs) may serve functional roles like those of mammal glycosaminoglycans, potentially both signaling and structural, through interactions with the collagen-like spongin fibers that comprise the sponge skeletal structure.^10^ Supporting this hypothesis, it is well established that carbohydrate-protein interactions are key drivers of early cell differentiation events^28^ and skeletal assembly.^29^ The primary example is the evolutionarily conserved Wnt signaling pathway, where heparan sulfate proteoglycans are extracellular regulators of Wnt ligand dispersal,^30, 31^ and the position of the sulfate groups on the polymers directly modulates Wnt signal transduction.^32^ Wnt pathway components are already present in sponges.^31, 33^ From a structural perspective, it is just as well established that various polysaccharides and glycosaminoglycans interact with collagen in mammalian extracellular matrix, providing a fibrous and tough, yet absorptive and compressive, extracellular matrix.^34^ A similar structural role might be envisioned in sponges, where sulfated or acidic polysaccharides interact with spongin to produce a tissue with the same material properties (compression, hydration, fibrous, tough).

Together, the research on carbohydrate-based biomolecules in Porifera to date sheds light on one key thread: their species-specific carbohydrate–carbohydrate interactions. However, a detailed investigation into the structure–function relationship of sulfated polysaccharides from diverse sponge species has yet to elucidate a structural role in which SSPs organize with spongin and spicules to create such unique epithelial cell contacts and overall tissue properties. Thus, we sought to further explore the role of SSPs in sponge tissue formation, bringing together glycomics and molecular pathology to generate a more complete picture of their natural functions. In the current work, we isolate anionic polysaccharides from two introduced marine demosponges of different orders found in Kāneʻohe Bay (Hawaiʻi)^35, 36^: *Gelliodes conulosa* (previously identified in Hawaiʻi as *G. wilsoni*)^36^ and *Mycale grandis* (**Fig. 1A**). For species with abundant extracted SSPs, we systematically evaluate their structure using mass spectrometry and NMR approaches (**Fig. 1B**). Meanwhile, for both species, we examine the protein–carbohydrate architecture and organization via histological methods. Together, with abundant SSPs isolated from one species and histological staining across both species, we begin to lay the foundation for how these anionic polysaccharides aid in the spongin and spicule organization of the sponge body.

**Figure 1.**
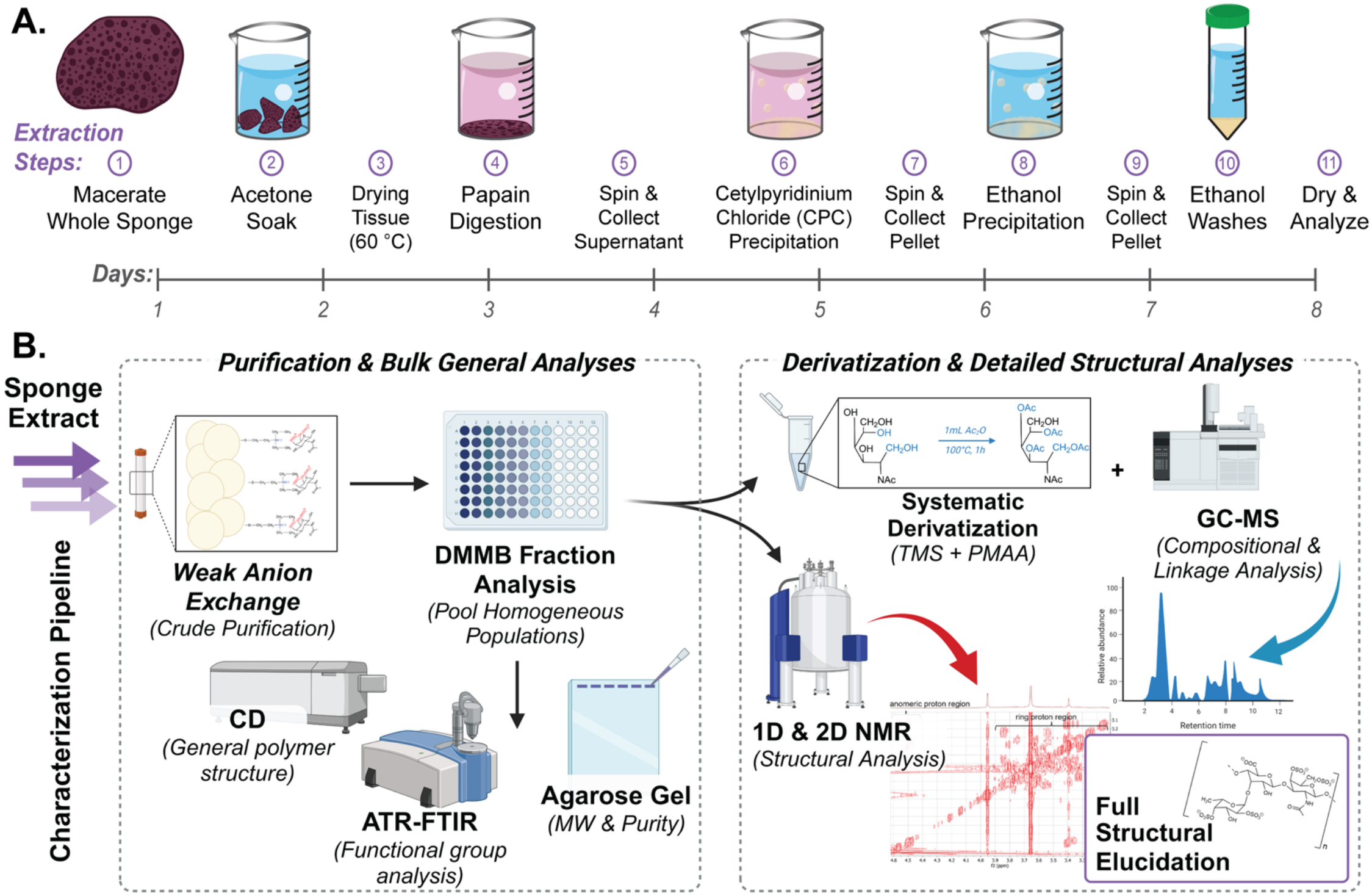
Procedural workflow of SSP extraction and characterization. (**A**) Extraction procedure of sponges include the following: delipidation (acetone soak), protease (papain) digestion, and cetylpyridinium chloride (CPC) precipitation of sulfated polysaccharide species. (**B**) Characterization of extracted SSPs followed an initial purification by weak anion exchange with sulfated polysaccharide fractions detected by 1,9-dimethyl-methylene blue (DMMB), and subsequent bulk polymer analysis was performed with circular dichroism (CD), infrared spectroscopy (ATR-FTIR), and agarose gel electrophoresis. Detailed chemical composition and structural analyses were then obtained by hydrolyzing and chemically derivatizing SSPs, followed by GC-MS and NMR analyses.

## Results

### Two Introduced Demosponges with Distinct Skeletal Architectures from Kāneʻohe Bay

Samples of the introduced *Gelliodes conulosa* (*G.c*) and *Mycale grandis* (*M.g*) were obtained by free diving in Kāneʻohe Bay, Hawaiʻi (**Fig. 2A**). *G. conulosa* is a member of the Haplosclerida order and the Niphatidae family in the Demosponge class of Porifera, and it was until recently identified in Hawaiʻi as *G. wilsoni*.^36^ Also known as the gray encrusting sponge, *G. conulosa* is found as thickly woven encrusting mats, fouling both harbor structures and native reefs in Kāneʻohe Bay. The sponge has a strikingly gray-purple color, and its tissue is fibrous, yet elastic and tough, with irregular tufts of fibers extending from the mat surface (**Fig. 2B**). In cross-section, *G. conulosa* generates a mesh of spicules that appear loosely organized under light microscopy (**Fig. 2B**).

**Figure 2.**
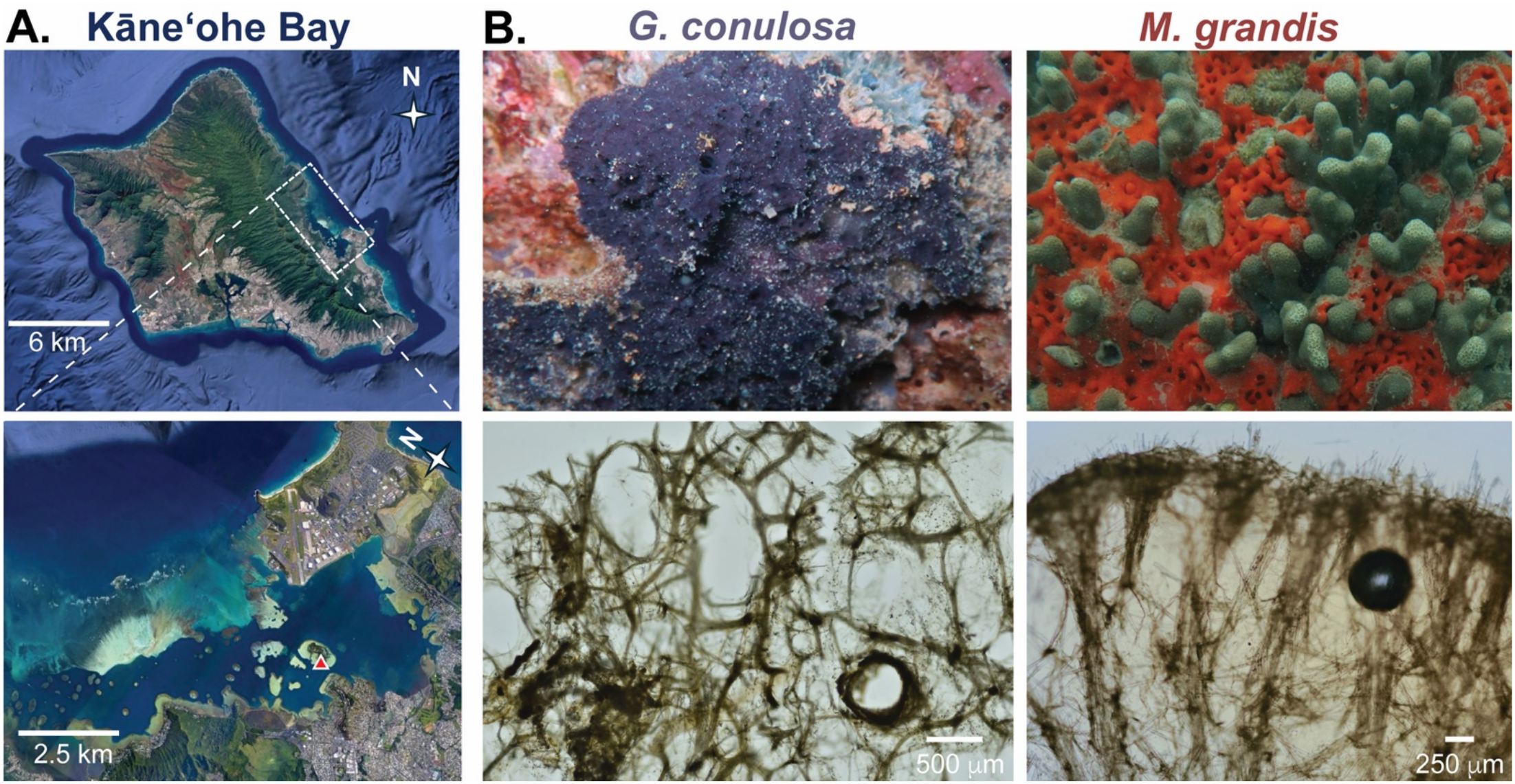
Collection site of sponges. (**A**) Island of O’ahu (top) and Kāneʻohe Bay (bottom). Triangle denotes the collection site of the sponge specimens. Image from Google Earth Pro v. 7.3.4 (March 28, 2025), Oʻahu, Hawaiʻi, USA (21°26′02.14″N, 157°58′01.80″W; elevation 58 km), accessed February 25, 2026. (**B**) In situ images (top) and light microscopy cross-sections (bottom) of sponge species analyzed in this study. *G. conulosa* (left), *M. grandis* (right).

*M. grandis* is a member of the Poecilosclerida order and the Mycalidae family in the demosponge class of Porifera. Commonly referred to as the orange keyhole sponge, the bright orange tissue of *M. grandis* can be found as thickly encrusting to lobate-massive cushions in shallow waters and harbors, where it overgrows reef corals (**Fig. 2B**).^35^ This sponge produces large ostia with deep tubular channels at its surface, resembling keyholes like its namesake. While this sponge tissue is highly fibrous, it is also largely cavernous and can easily be compressed or torn. In contrast to *G. conulosa*, *M. grandis* generates thicker, hierarchically ordered bundles of spicules that appear as florets under light microscopy (**Fig. 2B**).

Sponges exist naturally as holobionts and based on their associated microbial communities, are classified as either low microbial abundance (LMA) or high microbial abundance (HMA). *M. grandis* has been predicted to be an LMA species;^37–39^ the microbial status of *G. conulosa* has not been characterized. These two species were selected for this study for a few key reasons: (i) both are introduced to the region in which they were harvested, and thus their removal benefits the native ecosystem of Kāneʻohe Bay;^35, 36^ (ii) to our knowledge, there have been no reports on the structure and function of sulfated polysaccharides from these species, and none from the family Niphatidae; (iii) these species belong to distinct orders within the Demospongiae and differ in skeletal architecture; and (iv) they co-occur in the same habitat, which allows their tissues and polysaccharides to be compared directly.

### Two Polysaccharide Populations with Different Anionic Character are Extracted from G. conulosa

CPC-mediated precipitation provided crude extracts from *G.c* in 1.8% yield and from *M.g* in 0.016% yield, expressed as dry crude extract per dry, delipidated sponge tissue mass. Because the crude may retain CPC and salt, these values are not polysaccharide yields, but they indicate an approximately 110-fold greater recovery of CPC-precipitable material from *G. conulosa*. The literature-standard extraction and purification methods used here came with various roadblocks, the most extreme being a lack of solubility; taking a polymer out of solution allows for kinetic trapping during the drying process, which heavily obstructs resolubilization. This becomes a significant problem when trying to resuspend the crude for column purification and nearly every other downstream analysis. Improved extraction and solubilization procedures will be described separately (methods paper in preparation).

Upon weak anion exchange purification and subsequent 1,9-dimethylmethylene blue (DMMB) analysis of purified fractions, *G.c* crude extract produced two individual peaks (**Fig. 3A**, GC-1 and GC-2), suggesting that there are two predominant SSP species present in this sponge. Since *M.g* did not provide sufficient crude extract (0.4 mg), only the *G. conulosa* SSPs (GC-1 and GC-2) were carried forward for full structural characterization.

**Figure 3.**
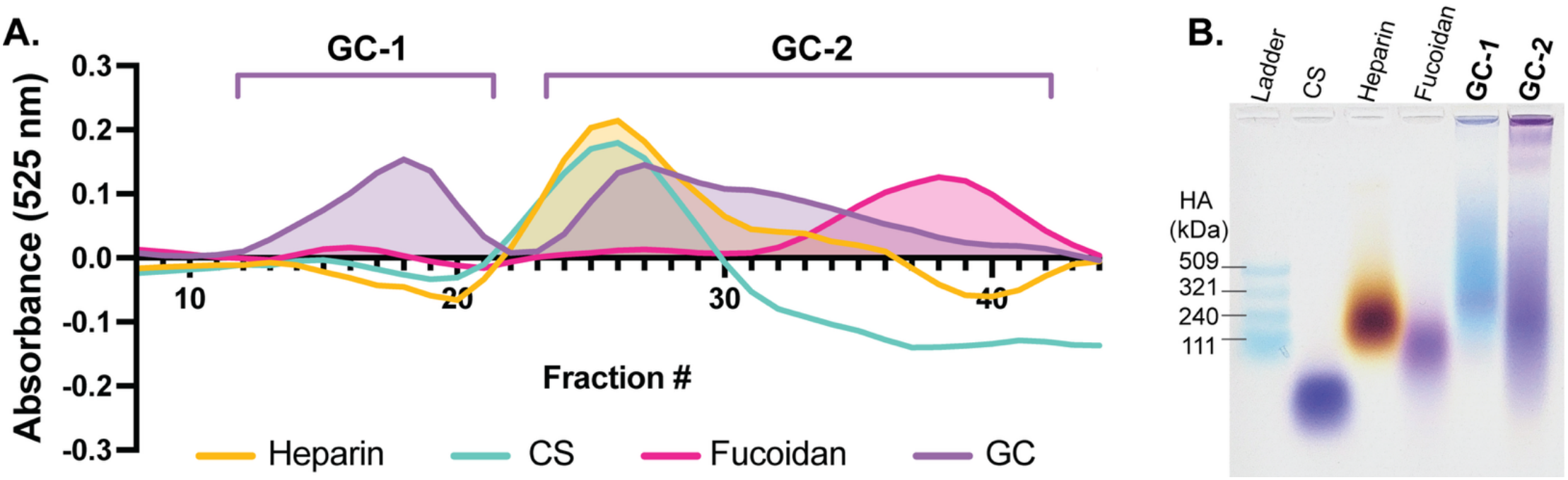
(**A**) DMMB absorbance profile of column fractions collection of FPLC-purified sulfated polysaccharide standards (Chondroitin Sulfate-A, blue; Heparin, pink; Fucoidan, green) and extracted SSPs (*G. conulosa*, purple). Absorbance was measured at 525 nm and plotted against fraction number. Two peaks in absorbance highlight two distinct SSP populations extracted from GC, where GC-1 represents pooled fractions 11-22, and GC-2 represents pooled fractions 24-44. (**B**) Sulfated polysaccharide agarose gel stained with Stains All, showing the same polysaccharide standards and SSP fractions obtained after FPLC purification alongside a hyaluronic acid (HA) molecular weight ladder. Coloration of the resulting bands are indicative of differences in polysaccharide anionic character interacting with Stains All.

Analogous purification and DMMB analysis of known GAGs (heparin and CS-A) and fucoidan indicate that the two GC SSPs differ in anionic character: GC-1 elutes before all three standards, whereas GC-2 elutes with CS-A and heparin and tails toward the position of fucoidan (**Fig. 3A**). Agarose gel electrophoresis with Stains-All staining supports this ranking (**Fig. 3B**). Stains-All is a cationic carbocyanine dye that binds anionic sites, and its color changes when dye molecules bound at neighboring sites interact (metachromasia).^40, 41^ The band’s color therefore reports the spacing of charges along the polymer, not the identity of the anionic group. Closely spaced charges bring bound dye molecules into stacked aggregates that absorb shorter wavelengths, giving the yellow/orange band of heparin, the most densely sulfated standard. Widely spaced charges give a blue band, as seen for the hyaluronan ladder, which carries a single carboxylate per disaccharide and no sulfate. Between these limits, CS-A, with one sulfate and one carboxylate per disaccharide, produces a deep blue/purple band well below the 100 kDa marker, consistent with its average MW of 30 kDa, and fucoidan produces a pink/magenta band at approximately 100 kDa. GC-1 stains light blue, closest to hyaluronan and lighter than CS-A, which indicates a low density of anionic groups, consistent with its early elution and with a glucuronic acid-rich, weakly sulfated polymer (**Table 1**, **Fig. 4B**). GC-2 stains purple/magenta, close to fucoidan, which indicates a higher density of sulfate groups and agrees with its later elution. Both GC-1 and GC-2 are high molecular weight glycopolymers, showing a larger molecular weight range than the commercially obtained standards, with GC-2 even showing a major amount of polymer retained in the well and not migrating through the gel. This gel result for GC-2 corresponds with the FPLC chromatogram, where a longer elution profile with a small shoulder starting at fraction 30 can be seen; this broad peak was not collected as two separate samples given the continuity of the peak overall.

**Figure 4.**
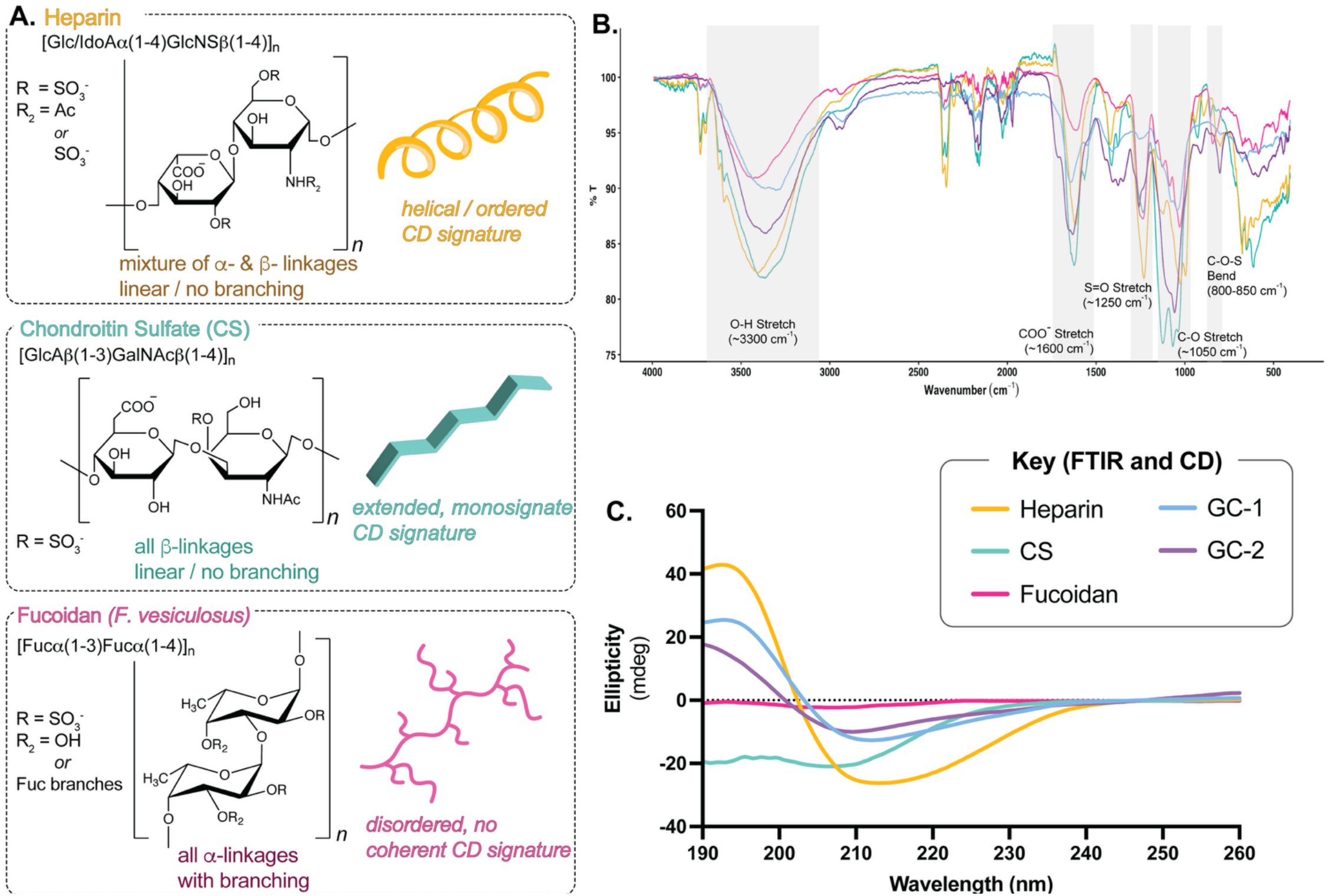
Bulk characterization of extracted, full MW SSPs. (**A**) Repeating disaccharide units of known sulfated polysaccharides used as standards throughout this work, including Heparin (pink), Chondroitin Sulfate-A (CS, blue), and Fucoidan from *F. vesiculosus* (green). Cartoons at right depict the chain conformations reported for each standard; differences in uronic acid configuration (α-L-IdoA in heparin; β-D-GlcA in CS-A) contribute to their different CD bands, and fucoidan lacks a CD chromophore. (**B**) Overlaid FTIR spectra of the standards heparin, CS, and fucoidan, and GC SSP populations GC-1 (purple) and GC-2 (yellow). Characteristic regions are highlighted in gray: O–H stretch (∼3300 cm^-1^), carboxylate COO⁻ asymmetric and symmetric stretches (∼1610 and ∼1415 cm^-1^), sulfate S=O stretch (∼1230 cm^-1^), ring C–O stretch (∼1040 cm^-1^) and C–O–S stretch (800–860 cm^-1^). (**C**) Circular dichroism (CD) spectroscopy of the same standard and experimental samples, shown as ellipticity (mdeg) at individualized concentrations detailed in the Methods section. Fucoidan, which lacks carboxyl and N-acetyl groups, is CD-silent in this range.

**Table 1.** Monosaccharide composition of the *G. conulosa* SSP fractions by methanolysis-TMS GC-MS (relative peak area %, quantified against monosaccharide standards; mean +/-SD, n=2). Other monos: unassigned peaks including a putative arabinofuranoside.

|  | **Glucose** | **Galactose** | **Mannose** | **Fucose** | **Xylose** | **Glucuronic Acid** | **N-Acetyl Monos** | **Other Monos** |
|---|---|---|---|---|---|---|---|---|
| GC-1 | 0.67 ± 0.1 | 14.1 ± 0.4 | 6.49 ± 0.2 | 8.58 ± 0.5 | 10.9 ± 1.9 | 43.3 ± 2.0 | 4.71 ± 1.2 | 11.2 ± 3.7 |
| GC-2 | 0.58 ± 0.8 | 23.5 ± 1.2 | 10.9 ± 0.0 | 9.52 ± 1.5 | 12.5 ± 4.6 | 30.8 ± 0.2 | 1.14 ± 0.1 | 10.9 ± 4.0 |

### GC-1 and GC-2 Share Heparin-like Chromophores but Differ in Sulfation

We then sought to perform functional group characterization on the fully intact purified biopolymers from *G.c*, using the known polysaccharide standards as a guidepost. To this end, we performed FTIR analysis on thin films of each sample (**Fig. 4B**). All samples show the broad O-H stretch near 3300 cm^-1^ and the C-O stretching envelope of the carbohydrate ring near 1040 cm^-1^. In the standards, sulfate esters give an S=O asymmetric stretch at 1231-1236 cm^-1^ and C-O-S bands between 800 and 860 cm^-1^, and carboxylates give asymmetric and symmetric COO⁻ stretches near 1610-1620 and 1415 cm^-1^. GC-1 shows a strong band near 1640 cm^-1^, where the asymmetric COO⁻ stretch overlaps the H–O–H bending band of bound water,^42^ and a symmetric COO⁻ stretch near 1410 cm^-1^, which is free of water absorption. Relative to the C–O band, the 1410 cm^-1^ band is comparable to those of CS-A and heparin, consistent with a uronic acid-rich polymer, and the S=O absorption is weak. GC-2 shows a broad S=O absorption at 1215-1250 cm^-1^, comparable in relative intensity to CS-A, with weaker carboxylate bands.

We next recorded circular dichroism (CD) spectra and compared the SSP signatures to well-established polysaccharide standards (**Fig. 4C**). In the far UV (190-260 nm), the CD of polysaccharides arises mainly from carboxyl and N-acetyl chromophores.^43, 44^ Sulfate esters likewise contribute no band in this window, as shown here by fucoidan, which is highly sulfated but lacks carboxyl and N-acetyl groups, and shows no ellipticity from 190-260 nm. The sign and shape of the carboxyl band depend on the configuration and conformation of the uronic acid residue,^43^ so polymers with the same chromophores can give different spectra. Heparin, whose uronic acid is mainly α-L-iduronic acid, produces a strong negative Cotton effect with a trough around 211 nm and a crossover near 202 nm. CS-A, which carries β-D-glucuronic acid and N-acetylgalactosamine, produces a weaker negative signal across the measured range. Both GC SSPs display a negative Cotton effect near 211 nm with a crossover around 201-203 nm, with trough intensities of about 55% (GC-1) and 40% (GC-2) of heparin’s on a mass basis. These bands show that both fractions contain carboxyl-bearing residues, GC-1 more than GC-2, consistent with their composition (**Table 1**). The CD therefore reports shared chromophores rather than a particular GAG-like or fucoidan-like structure; the compositional and NMR analyses below address the structures themselves.

### Composition and NMR Identify Glucuronic Acid-Rich Heteropolysaccharides with Terminal Glucuronic Acid

SSPs were depolymerized by methanolysis, derivatized with trimethylsilane and analyzed via GC-MS to determine monosaccharide composition across the two extracted species, GC-1 and GC-2 (**Table 1**). Both fractions are dominated by glucuronic acid (GC-1, 43%; GC-2, 31%), with galactose as the main neutral sugar (14% and 24%) and smaller amounts of xylose, mannose and fucose. Glucose is a minor component (<1%) in both. GC-1 contains more N-acetylhexosamine than GC-2 (4.7% vs 1.1%) and proportionally more GlcA, whereas GC-2 is richer in galactose and mannose. These compositions are those of acidic heteropolysaccharides rather than of a glycosaminoglycan repeat, in which hexosamine would approach half of all residues. Compositional analysis alone cannot define a backbone or branching pattern, so we turned to NMR spectroscopy to further elucidate the organization of the monosaccharides in these larger biopolymers.

To examine how the monosaccharides detected by GC-MS are assembled in each fraction, we recorded 1D ^1^H and 2D ^1^H-^13^C HSQC NMR spectra of GC-1, GC-2 (**Fig. 5**) and a fucoidan reference (**Supplementary Data**). Both sponge fractions gave a broad ^1^H envelope in the sugar ring region (δH 3.2–4.3) with a minor set of sharper resonances, as reported for sulfated polysaccharides from other sponges.^27, 45^ Intriguingly, neither fraction resembled fucoidan: the intense α-anomeric correlations of sulfated α-fucose that dominate the fucoidan spectrum (δH 5.0–5.5 / δC 97–103) were absent, and only weak α-anomeric signals (δH 5.39 and 5.25, each about 3-4% of residues) were observed in GC-1. Both fractions show methyl resonances at δH 1.2–1.3, consistent with the fucose detected by GC-MS, but they overlap an aliphatic (CH_2_)_n_ envelope (δH/δC 1.26/32.2) and fall outside the ^13^C window of the HSQC, so they were not assigned.

**Figure 5.**
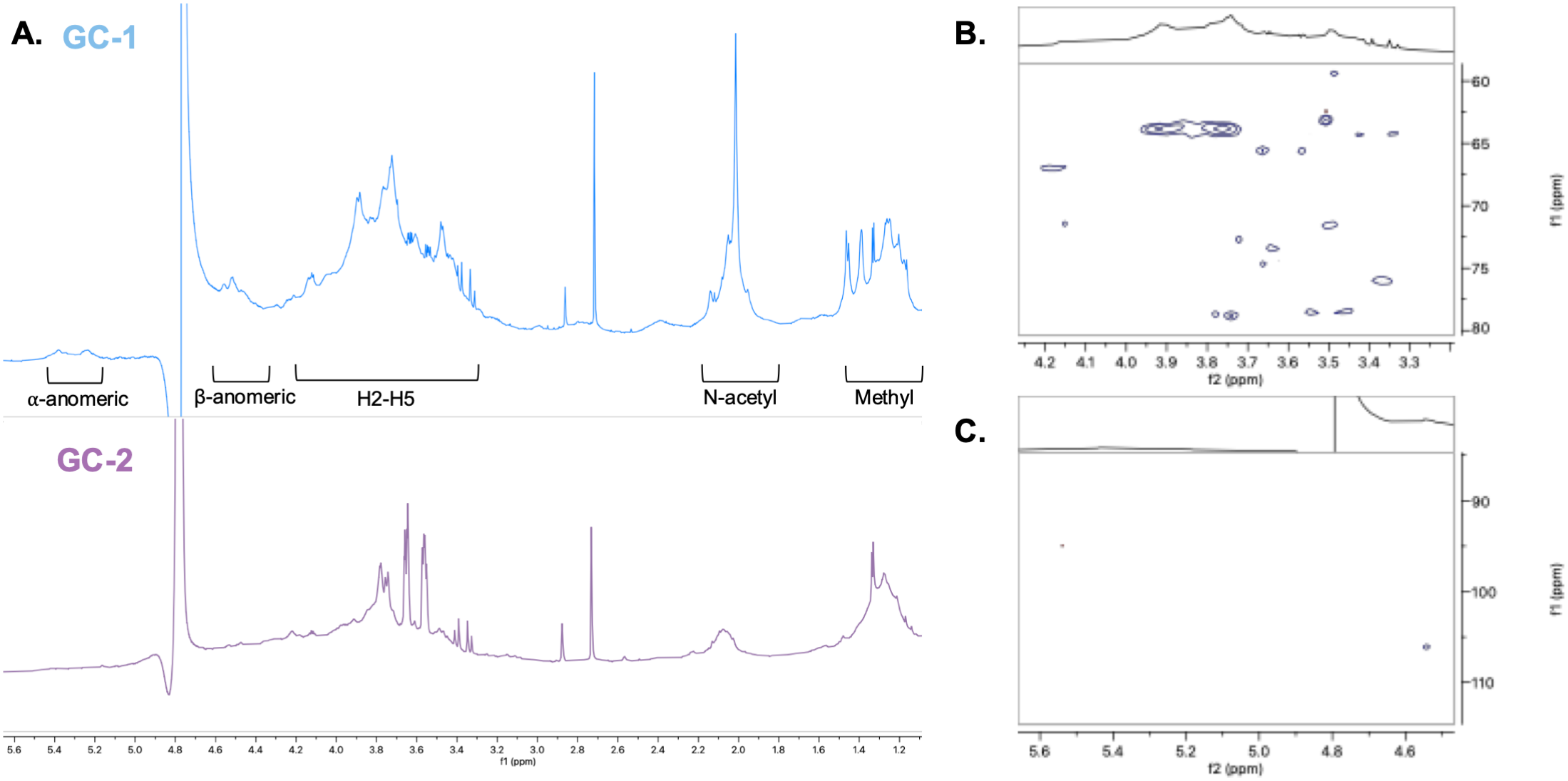
NMR analysis of anionic polysaccharides from *G. conulosa*. (**A**) ^1^H NMR of GC-1 (top, blue) and GC-2 (bottom, purple), highlighting carbohydrate proton regions of interest. (**B**) GC-1 HSQC NMR inset of H2-H5 protons. (**C**) GC-1 HSQC NMR inset of anomeric protons.

The resolved signals distinguish the two fractions and are in line with the preceding analyses. In GC-1, the HSQC contains the five ring CH correlations of a β-glucuronic acid residue (δH/δC 4.53/105.9, 3.38/75.6, 3.54/78.1, 3.60/74.2 and 3.72/78.5),^46^ consistent with the GlcA content found by GC-MS, together with hexose hydroxymethyl signals (δC 63.5) and a sharp N-acetyl methyl resonance (δH 2.01; about 0.2 per residue), consistent with the N-acetylhexosamine detected. These five correlations agree within 0.5 ppm (^13^C) and 0.08 ppm (^1^H) with the values predicted by CASPER for a non-reducing terminal β-GlcA,^47, 48^ whereas predictions for α-GlcA or for GlcA substituted at O-2 or O-3 differ by more than 7 ppm at one or more carbons. A further set of correlations at δH 3.87–4.03 / δC 71.9 matches the C-6 predicted for a β-galactose substituted at O-6 (δH 3.85–4.08 / δC 71.4–71.7), consistent with β-GlcA-(1→6)-β-Gal side units.

In GC-2, the corresponding β-linked ring signals are weak; only a weak N-acetyl resonance is present (δH. ∼2.0), in line with its low N-acetyl monosaccharide content (1.1 %) and the hydroxymethyl region is dominated by a single galactose-type correlation (δH/δC 3.76/63.7), in line with its galactose-rich composition. GC-2 additionally shows a group of correlations at δH 4.09–4.19 / δC 70–71 that is absent from GC-1; these shifts fall in the range reported for C-6 of 6-O-substituted or 6-O-sulfated galactose.^46, 49^ In neither fraction were correlations detected between δC 80 and 90, where glycosylated ring carbons of 3- and 4-linked residues resonate. Because the resolved anomeric signals account for only about 10–15 % of the residues, we attribute the sharp resonances to flexible side-chain termini and conclude that the backbone signals are broadened beyond detection under these conditions. The NMR data therefore distinguish GC-1 and GC-2 as distinct polymeric fractions: GC-1 carries terminal β-glucuronic acid and N-acetylated residues, and GC-2 is richer in galactose, with signals consistent with substitution at O-6 of galactose. This agrees with their different elution from the anion-exchange column and their different Stains-All colors in agarose gel analysis. Backbone linkage positions and sites of sulfation remain to be established.

### Sponge Histology Reveals Co-Localized Sulfated Polysaccharides and Fibrillar Collagen-like Proteins

To observe the spatial arrangement and distribution of these biomolecules across sponge tissue, we turned to histology. Tissue slices from both *G. conulosa* and *M. grandis* were treated with HF to remove spicules before histological staining. Tissue slices were stained with RGB (a combination of Sirius Red, Fast Green, and Alcian Blue), as well as independently with Sirius Red and Alcian Blue (**Supplemental Data**). Alcian Blue was applied at pH 1, where carboxylates are protonated, so its staining reports sulfated polysaccharides.^50^ We first noted that *G. conulosa* tissues had no remaining spicules, while *M. grandis* tissue slices still contained some spicule content (**Fig. 6A**). While this did not interfere with our histological analyses, it indicated that *M. grandis* has a greater, denser spicule content than *G. conulosa*, as the two sponge tissues experienced the same HF treatment conditions. We next observed a distinct difference in the overall RGB staining profiles of *G. conulosa* and *M. grandis*: *G. conulosa* tissue overall exhibits a greater mosaic of staining coloration, while *M. grandis* is overall more red. Based on the stain properties, this indicates a difference in the ratio of protein (e.g. spongin) to sulfated polysaccharides (e.g. SSPs), where *M. grandis* appears to have a markedly higher spongin:SSP content than *G. conulosa*. This observation agrees with the difference in crude extract yield between the two species.

**Figure 6.**
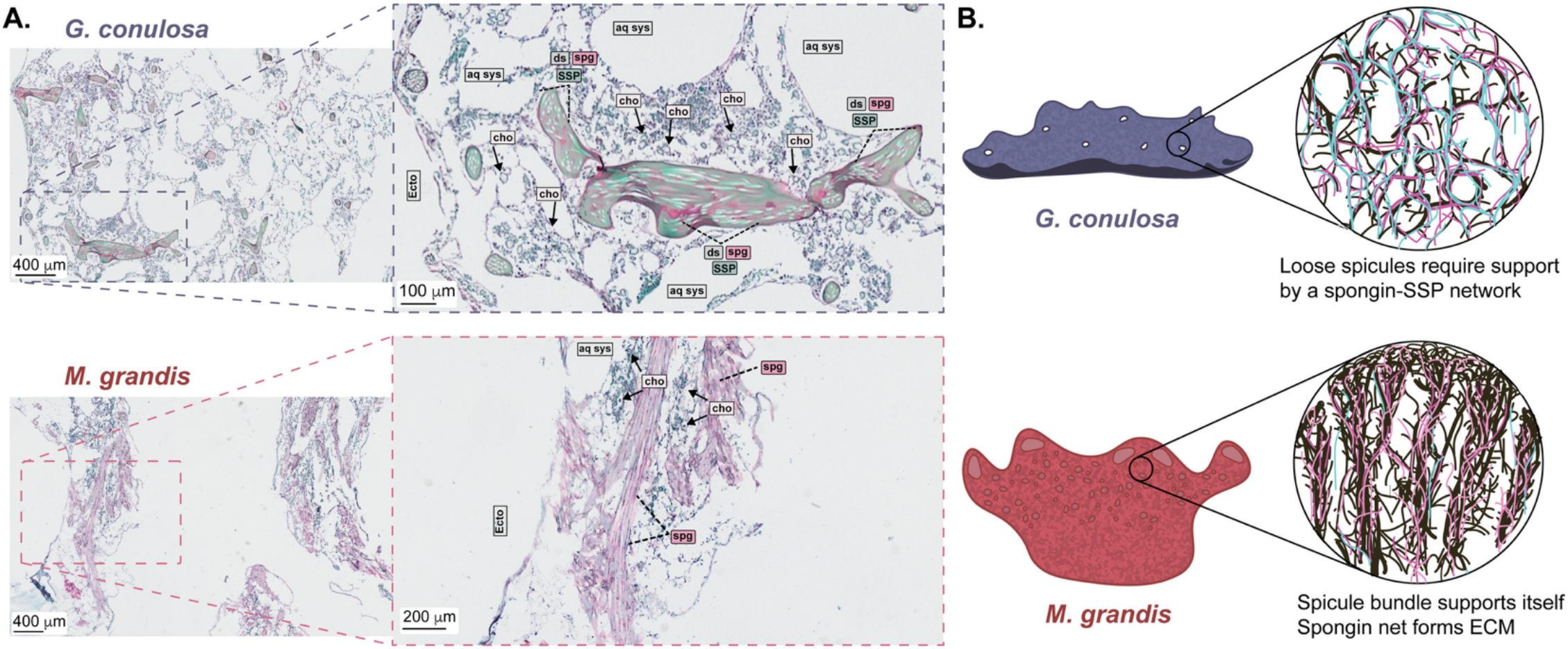
Sulfated polysaccharides support loose spicule arrangements. (**A**) Histology of 10 μm *G. conulosa* (top) and *M. grandis* (bottom) tissue slices, stained with RGB stain, which includes Sirius red (proteins), alcian blue (sulfated polysaccharides), and fast green (non-collagenous proteins). (**B**) Cartoon representation of hypothesized role of sulfated polysaccharides in building spicule support for sponges with low spicule density. Histology annotations: Ecto = ectosome; aq sys = aquiferous system; cho = choanocyte; ds = dissolved spicule; spg = spongin; SSP = sponge sulfated polysaccharide

Further, zoomed-in analysis of the histological samples revealed differences in the structural organization spongin and SSPs between the two species. Insets of tissue slices (**Fig. 6A**, **top**) show that *G. conulosa* produces bundles of spongin (red) and SSPs (blue) co-localized (teal), with white gaps showing where the dissolved spicules would have been. Meanwhile, *M. grandis* shows fiber-like organization of primarily spongin-containing proteins, with much lower co-localized blue staining from SSPs (**Fig. 6A**, **bottom**). In certain areas of the tissue, remaining spicules can be seen aligned alongside the spongin fibers. We reason that these differences arise from the distinct overarching tissue architecture and known spicule arrangement of each sponge species (as pictured from light microscopy, **Fig. 2B**). *G. conulosa*, an encrusting sponge that tends to form thinner mats, generates a mesh of spicules that appear loosely organized under light microscopy. *M. grandis*, an encrusting sponge that forms thicker and more globular masses, generates thicker, hierarchically ordered bundles of spicules that appear as florets under light microscopy. Merging the spicule phenotype of each sponge species with their respective histological stained tissues and SSP yields, we propose the following role of SSPs in sponge tissue architecture: for sponges with loosely organized spicules, they require co-localized/dual support by both spongin and SSPs to achieve sufficient tissue strength and plasticity; meanwhile for sponges with tightly and hierarchically organized spicules, a predominantly spongin-containing support network enables globular rigidity (i.e. sponge height) and compression resistance (**Fig. 6B**).

## Discussion

Sulfated and acidic polysaccharides have been described from only a small fraction of marine sponges, roughly 24 of about 9,250 described species (0.26%), and near-complete structures exist for about five (0.05%).^20, 21^ Here we extracted anionic polysaccharides from two co-occurring Kāneʻohe Bay demosponges from different orders and found that they differ sharply in both yield and tissue organization. *G. conulosa* yielded two anionic polysaccharide populations, GC-1 and GC-2, whereas *M. grandis* yielded too little material for purification. To our knowledge, these are the first polysaccharides characterized from the family Niphatidae.

Both fractions are dominated by glucuronic acid (43 % and 31 %), with galactose as the main neutral sugar and smaller amounts of xylose, mannose and fucose. Hexosamine accounts for less than 5 % of residues in either fraction. A glycosaminoglycan repeat would place hexosamine near half of all residues, so neither fraction can be a chondroitin, heparan or hyaluronan-type chain, and the NMR spectra contain no GalNAc C-2 or substituted GlcA signals of such repeats. The heparin-like CD signatures of both fractions therefore should not be read as evidence of a GAG-like structure. In the far-UV, polysaccharide CD arises mainly from carboxyl and acetamido chromophores,^51^ so a uronic acid-rich polymer is expected to give a negative band near 210 nm, regardless of its backbone structure. Consistent with this, the CD band intensity of GC-1 per carboxyl- or acetamido-bearing residue falls between those of heparin and CS-A, and fucoidan, which lacks both chromophores, is silent. The sponge fractions are thus spectroscopically similar to heparin, while structurally distinct from it.

The two fractions differ in charge density rather than in sugar type. GC-1 elutes earlier from DEAE, stains light blue with Stains-All like hyaluronan, and shows strong carboxylate but weak S=O absorptions by FTIR. Together, these indicate that its anionic character comes mostly from uronic acid carboxylates. GC-2 elutes later, stains magenta like fucoidan, and shows a broad S=O band, which indicates a higher density of sulfate groups on a polymer that is somewhat richer in galactose and mannose. In this respect, GC-2 resembles the sulfated galactose-containing polysaccharides of other sponges and algae more than GC-1 does.^27, 52^ Whether GC-1 and GC-2 are separate polymers or differently sulfated forms of one polymer family cannot yet be decided. Their similar neutral-sugar profiles and the continuous elution tail of GC-2 are compatible with a family of related chains that differ in branching and sulfation.

The NMR data constrain where the glucuronic acid sits. In GC-1, the resolved GlcA spin system has unsubstituted C-2, C-3 and C-4, and its shifts agree with those predicted for a non-reducing terminal β-GlcA.^47^ A further set of correlations matches C-6 of a galactose substituted at O-6, consistent with β-GlcA-(1→6)-β-Gal side units. This motif is known from plant arabinogalactans, where terminal GlcA on 6-linked galactose binds Ca^2+^,^53, 54^ and terminal β-GlcA on galactose occurs in microbial capsular and exopolysaccharides.^55–57^ It has not, to our knowledge, been reported from an animal. The resolved signals, however, account for only about 10–15 % of the residues, and no glycosylated ring carbons of 3- or 4-linked residues were detected. We therefore propose that GC-1 and GC-2 consist of a backbone carrying short, mobile side chains terminated by GlcA. The backbone residues are likely present in the broad ^1^H envelope rather than absent: in a high-molecular-weight chain they tumble more slowly than side-chain termini, so their signals are broadened and attenuated in the constant-time HSQC used here. Two arrangements remain possible: GlcA may also occur within the backbone, or the polymer may be densely branched with nearly all of its GlcA at side-chain ends. Methylation analysis after carboxyl reduction, HMBC and NOESY at elevated temperature, and partial acid hydrolysis to release aldobiouronic acids will distinguish them.

The best-characterized sponge polysaccharides fall into two groups. Mourão and co-workers described sulfated, fucose- and galactose-containing polysaccharides from *Chondrilla* and other species, whose sulfation patterns differ between species,^27^ and an acidic glycogen from *Aplysina fulva*.^45^ The *G. conulosa* fractions resemble neither closely. Their glucose content is under 1%, ruling out a glucan backbone, and they are far richer in uronic acid. The closest compositional analogues are the uronic acid-rich glycans of the *Microciona prolifera* aggregation factor^24, 58^ and the GlcA-containing sulfated polysaccharide of *Ophlitaspongia tenuis*.^59, 60^ The *Microciona* glycans mediate species-specific, Ca^2+^-dependent cell aggregation through carbohydrate–carbohydrate interactions.^24^ Clustered terminal GlcA carboxylates, as proposed for GC-1, are a plausible Ca^2+^-binding motif, and testing whether GC-1 and GC-2 self-associate in the presence of Ca^2+^ is a direct next step.^59, 60^

In RGB-stained sections of *G. conulosa*, Alcian Blue (sulfated polysaccharide) and Sirius Red (spongin) overlap throughout the fiber bundles, so that co-localized regions appear teal, whereas *M. grandis* sections are dominated by red spongin fibers with little blue or teal and contain denser spicule bundles. *G. conulosa* also yielded approximately 110-fold more CPC-precipitated material than *M. grandis*, in agreement with the histology. We propose that in a sponge with a loose spicule mesh, sulfated and uronic acid-rich polysaccharides interwoven with spongin contribute to the elastic, fibrous tissue that characterizes *G. conulosa*, whereas a sponge with hierarchically bundled spicules relies mainly on spongin and mineral for rigidity. This parallels the collagen–proteoglycan partnership of vertebrate extracellular matrix, in which anionic polysaccharides hydrate and organize collagen fibrils.^34, 61^ At the current moment this hypothesis rests on two species and on correlation; fully validating this hypothesis will require additional species spanning a range of spicule architectures and evolutionary trajectories, mechanical measurements of the tissues, and, ideally, genetic perturbation of the sulfated polysaccharide and spongin polymers to determine their individual impact sponge tissue architecture.

To begin connecting these structures to their biosynthesis, we assembled the publicly available whole-genome reads of *G. conulosa* (SRR28167757,^62^ deposited as *G. wilsoni*^36^) and searched the sponge-derived contigs for enzymes that would be needed to build a GlcA-rich, galactose-containing polymer (**Supplementary Data**). The genome encodes the complete pathway for the nucleotide sugars these polymers require, including UDP-glucose 6-dehydrogenase (UGDH), the only route to UDP-GlcA; UDP-xylose synthase; UDP-galactose 4-epimerase; and both enzymes of de novo GDP-fucose synthesis. It also encodes Golgi transporters for UDP-GlcA and for the sulfate donor PAPS, and the PAPS synthases. It contains homologs of the enzymes that build the glycosaminoglycan linkage region in other animals: protein xylosyltransferase, β4-galactosyltransferase 7, β3-galactosyltransferases (GT31) and several β3-glucuronyltransferases (GT43). It also carries one homolog for each of the HNK-1-type GlcA 3-O-sulfotransferase (CHST10) and the uronyl 2-O-sulfotransferase family. By contrast, we found no homolog of the C5-epimerases that convert GlcA to iduronic acid (GLCE, DSE). This agrees with the β-D-GlcA identified by NMR and with the absence of classical GAGs reported for sponges.^63^ We also found no homolog of the plant GT14 glucuronyltransferases that add GlcA to O-6 of galactose in arabinogalactans,^64^ so the enzyme that forms the β-GlcA-(1→6)-Gal unit proposed here remains to be identified. Because this search used a fragmented short-read assembly, the absence of a gene is provisional. Gene models, phylogenetic placement and expression data will be needed to assign activities. Even so, these results show that the sponge has the machinery to make, transfer and sulfate glucuronic acid, which is consistent with GC-1 and GC-2 being host-derived.

## Materials & Methods

All chemicals were obtained from Sigma Aldrich. For any specialized reagents and equipment, their specific commercial source is noted in parentheses next to the item in its experimental section below.

### Sponge tissue harvesting

Sponge specimens were collected in October 2025 at a depth of 3 m from the floating dock supporting the coral nursery at the Hawaiʻi Institute of Marine Biology. Individual sponges representing each species were subsampled by excising a 1 cm^3^ tissue fragment using a scalpel. Each sample was placed in an individual Ziploc bag containing ample seawater and maintained until further processing.

### Histology

#### Tissue Preparation

All histological methods were performed following established methods.^65^ Within two hours of collection, samples were fixed in 9 mL of Bouin’s fixative for 30 hours and subsequently transferred to 70% ethanol for preservation. Preserved specimens were then shipped overnight to Brown University for further processing and analysis. The tissue was rinsed in distilled water for 2x 10-15 minutes and then stored in 70% ethanol for shipment. The tissues were stored in 70% ethanol at 4 °C until further analysis. All following rinses and soaks were done in a 200 mL volume. A razor blade was used to cut sponge tissues to the following approximate dimensions: 2.5 cm wide, 4 cm long, and less than 1.5 cm thick. The tissues were rinsed in distilled water for 10-15 minutes twice to remove ethanol. Sponge tissues were decalcified via soaking in HCl buffer (1.2 M HCl supplemented with 2.7 mM EDTA) for two days in a fume hood. Post decalcification, tissues were soaked in DI water for three 25-minute periods, with fresh water being used each time. The samples were dehydrated via a one-hour ethanol soak in 50% ethanol, followed by a one-hour soak in 70% ethanol. The tissues were then transferred to Teflon vials (Savillex) for desilicification, where 3-8 mL of 4% (v/v) hydrofluoric acid prepared in 70% ethanol was added until the tissue was submerged. The specimens were left at 4 °C for 24 hours. The specimens were submerged in 3-5 mL 70% ethanol for 20 minutes, to remove any residual HF. The samples were then transferred to 15 mL falcon tubes and submerged in 10 mL of new 70% ethanol so that they could be transferred to Brown’s Molecular Pathology Facility, where paraffin embedding, sectioning, and staining were performed.

#### Paraffin Processing

A Leica ASP300S, an automated tissue processor, was used to prep and embed tissues in paraffin. The protocol was as follows: 70% ethanol for one hour, 95% ethanol for one hour, 2X 100% ethanol for one hour, 2X Xylene for 1.5-hour, and 3X paraffin at 60 °C for two hours. All steps under vacuum and pressure settings.

#### Tissue Sectioning

10 μm sections were cut from the paraffin embedded samples using a Microm HM 355S microtome.

#### Deparaffinization

Slides were deparaffinized in 2 changes of xylene for 5 minutes each, followed by 10 dips each of a graded series of ethanol (100%, 95%, 70%) and then rinsed in deionized water

#### Alcian Blue Staining

Slides were stained in 1% alcian blue 8GX (in 3% acetic acid solution, pH 1) for 20 minutes. Slides were then dipped in water (∼5 Dips). Slides were then rinsed in running tap water for 2 minutes. Slides were counter stained in 0.04% Fast Green FCF for 20 minutes. Slides then underwent two changes of 100% ethanol, clear in xylene, and were mounted with xylene soluble mounting medium.

#### Sirius Red Staining

Slides were stained in 0.1% Sirius Red (in saturated picric acid solution) for 60 minutes. Slides were rinsed in 2 changes of acidified water (1% acetic acid in deionized water) for 3 minutes. Slides were then placed in Weigert’s Iron Hematoxylin for 5 minutes and then rinsed for 5 minutes under running deionized water. Slides then underwent two changes of 100% ethanol, clear in xylene, and were mounted with xylene soluble mounting medium.

#### RGB Trichome Staining

Slides were stained in 1% alcian blue 8GX (in 3% acetic acid solution, pH 1) for 20 minutes. Slides were then dipped in water (∼5 Dips). Slides were then stained in 0.04% Fast Green FCF (in distilled water) for 20 minutes. Slides were then rinsed in running deionized water for 2 minutes. Slides were stained in 0.1% Sirius Red (in saturated picric acid solution) for 60 minutes. Slides were rinsed in 2 changes of acidified water (1% acetic acid in deionized water) for 3 minutes. Slides then underwent two changes of 100% ethanol, clear in xylene, and were mounted with xylene soluble mounting medium.

#### Slide Imaging & Analysis

All slides were imaged at the Leduc Bioimaging Facility at Brown University. The Evident Scientific VS200 Slide Scanner was used at 10x magnification. Raw images were analyzed in QuPath v0.7.0.^66^

### Polysaccharide extraction & purification

#### Extraction and Precipitation

All extraction procedures were adopted from literature methods.^18, 26, 67, 68^ Sponge tissue was removed from storage at -80 °C and allowed to thaw at room temperature overnight. Once thawed, the sponge was chopped using a razor blade and then immersed in acetone for 24 hours at 4 °C. This step was repeated twice more, for a total of 3 days in the acetone soak, with fresh acetone being used each time. The volume (mL) of acetone used was equivalent to ten times the gram amount of starting sponge material. The sponge was then dried in an oven at 60 °C until completely dry, typically overnight. Subsequent processing steps are detailed for 10 g of dry sponge tissue; any other mass would proportionately adjust the volume of solvents/buffer used in the following steps. For 10g of dried tissue, resuspension was done in 300 mL of 0.1 M sodium acetate buffer (pH 5.0) supplemented with 1 g papain, 5 mM cysteine, and 5 mM EDTA. The suspension was incubated at 60 °C for 24 hours, after which the suspension was centrifuged at 2,460 x g for 15 min (10 °C). The supernatant was collected into a new container and heated at 100 °C for 10 minutes then cooled to room temperature (RT) for 15 minutes. The supernatant was then precipitated with 37.5 mL of 10% (w/v) cetylpyridinium chloride (CPC) in 4% ethanol solution (v/v). The CPC mixture was left at RT for 24 hours, after which the sample was centrifuged at 2,460 x g for 15 min (RT). The supernatant was discarded, and the pellet was then resuspended in 150 mL of 2 M NaCl:ethanol (100:15, v/v). The new solution was re-precipitated in 300 mL of 95% ethanol for 24 hours at 4 °C. The precipitate was collected via centrifugation at 2,460 x g for 15 mins (RT). The pellet was washed twice with 30 mL of cold 80% ethanol, then once with 30 mL of cold 95% ethanol. Final product was dried overnight in oven at 60 °C. Dry weight of the crude carbohydrate pellet provided extraction yield from dry sponge tissue mass.

#### FPLC Purification

CPC-precipitated SSPs were then purified over weak anion exchange DEAE resin following established protocols.^27, 45, 67^ Briefly, anywhere from 15-80 mg of the SSP-dominant crude sponge extract was applied to the HiPrep DEAE FF 16/10 column (Cytiva) using a BioRad NGC FPLC unit. The crude extract was resuspended in as much 15mM sodium acetate buffer (10mM EDTA, pH 5.5) as needed to achieve solvation, and the solution was also heated to 60 °C to aid in solvation. Solvent A comprised of 15 mM sodium acetate buffer (pH 5.5) supplemented with 10mM EDTA, and solvent B comprised of 3 M NaCl in the same sodium acetate buffer (solvent A). The crude compound was applied to the column and purified using a gradient of 0-2 M NaCl at 2.5 mL/min, collecting 5.5 mL fractions. Each fraction was analyzed for polysaccharide content using the colorimetric DMMB assay (detailed below), producing a polysaccharide elution chromatogram. Fractions that comprise a single peak in the resulting chromatogram are pooled, dialyzed extensively in MQ water to remove excess buffer, salt and EDTA, and then are lyophilized. This weight is also used to resuspended the samples to an approximate concentration of ∼1mg/mL, aliquoting the solution to produce individual working tubes containing 5 mg of extracted carbohydrate. These aliquots were lyophilized once more for storage at -20 °C (near term) or -80 °C (long term).

#### DMMB Assay

After FPLC purification, 47.5 μL of each fraction was added to individual wells in a clear 96 well plate to identify fractions containing sulfated polysaccharides. Chondroitin sulfate-A (bovine), heparin (porcine, from Smithfield BioScience), and fucoidan (from *Fucus vesiculosus*) served as standards for the assay, each undergoing the same FPLC purification as described above (and regardless of starting purity). To each well, 2.5 μL of 25 mM HCl was added to ensure low pH and appropriate ionization of sulfate groups, followed by addition of 200 μL DMMB solution (16 mg/L DMMB in 40 mM glycine and 40 mM NaCl, pH 3.0). After brief mixing, the plate was transferred to a microplate reader, and absorbance was read at 525 nm. The plate was read a minimum of 3 times to obtain triplicate instrument measurements, and the average DMMB values are used to generate the resulting chromatogram.

### Chemical Characterizations

#### Sulfated Polysaccharide Agarose

The agarose gel-based separation of purified SSPs was performed using established methods for glycosaminoglycan analysis.^41, 69^ Samples were prepared for gel analysis by adding 15 μL of standard (1 μg/μL) or experimental sample (5 μg/μL) with 15 μL of loading dye (25 g sucrose, 50 mg phenol red, and 25 mg bromophenol blue in 50 mL MQ water).^70^ The Select-HATM LoLadder (Echelon Biosciences) was utilized as a molecular weight reference ladder and was prepared in the same 15 μL ratio as stated above. A 1% agarose gel prepared in a 0.04 M barium acetate buffer (pH 5.8) was cast, maintaining gel thickness at 5 mm. The gel was run at 4 °C using pre-chilled 0.05 M 1,2-diaminopropane buffer (pH 9.0) for 90 minutes at 165 V. The gel was then soaked in a 0.2% CPC solution overnight. The next day, the gel was stained in freshly prepared toluidine blue (0.1% in ethanol:water:acetic acid, 50:49:1, v/v/v) for 30 minutes, then destained with ethanol:water:acetic acid (50:49:1, v/v/v) until background staining was no longer visible (typically done overnight). The gel was stained once more with Stains-All (0.005% solution prepared in ethanol:water, 50:50, v/v) overnight, then destained with DI water until background staining was no longer visible (approximately 2 hours with fresh water every 30 minutes).

#### Fourier Transform Infrared Spectroscopy (FTIR)

Thin film FTIR was conducted by placing 5 μL of glycopolymer solutions (5 mg/mL in MQ water) on the spectrometer crystal and allowing it to dry (Jasco FT/IR-4X). The IR spectra were then collected and processed (smoothing and baseline correction) in the instrument software (Spectra Manager). Final spectra were worked up in R studio, where a simple moving average (SMA) filter was applied to the dataset using a sliding window size of k = 31 to further smooth the spectra.

#### Circular Dichroism (CD) Spectroscopy

Samples for CD were prepared in MQ water to the following concentrations: 1mg/mL for CS and Fucoidan, 0.75 mg/mL for Heparin and GC-2, and 0.66 mg/mL for GC-1. Samples were placed in a 10 mm quartz cuvette and loaded into the spectrometer for analysis of ellipticity from 190-260 nm (Jasco J-815 Spectropolarimeter).

#### Chemical Derivatizations for Compositional Analysis

All methods described below are adopted from those previously described by Merckle and Poppe.^71^

##### Methanolysis

Anionic polysaccharides (100 μg) were depolymerized via methanolysis with 1M methanolic HCl. Reactions were run in a microscale condenser set up overnight (max 16 hours) at 80 °C. Methanolic HCl (500 μL) was used to resuspend 20 μg of inositol (internal standard) along with the anionic polysaccharide of interest. The resuspended sample was added to a 3 mL vial that complemented the microscale condenser. After reaction completion, contents were transferred to a 1-dram vial. The reaction vessel was rinsed twice with 250 μL of methanol and transferred to the same dram vial. The reactions were dried under a stream of nitrogen with gentle heating (40 °C). Once dried, 250 μL of methanol was added to each sample, and they were dried again. This was repeated once more.

##### N-Acetylation

The polymers were then re-N-acetylated by resuspending them in 200 μL of methanol and adding 40 μL of both pyridine and acetic anhydride. The reactions were sealed and left to reaction at room temperature for 18 hours. Reaction completion was monitored by stationary TLC with the ninhydrin stain via disappearance of an amine spot. The reaction was stopped by evaporation with nitrogen at 40 °C.

##### Silylation

To each of the polymers, 200 μL of 1-(trimethylsilyl)imidazole:pyridine mixture (Tri-Sil Z, Sigma) was added. The cap was shut tightly and wrapped with parafilm, and the reaction was run for 20 minutes at 80 °C. After cooling to room temperature, the reactions were dried under a gentle stream of nitrogen. The drying process was carefully monitored and halted once all solvent was removed, as the products are volatile after silylation. The products were extracted by adding 500 μL of hexanes to the sample, thoroughly mixing with the dried material and transferring to a fresh 1-dram vial. This was repeated once more, for a total of 1000 μL. Just over half (∼750 μL) of the sample was filtered into a mass spectrometry vial for analysis. An additional 750 μL of hexanes were used to dilute the sample before GC-MS.

#### Gas Chromatography-Mass Spectrometry (GC-MS)

Derivatized samples were analyzed by GC–MS using an Agilent 7890B GC system, coupled to an Agilent 5977A mass selective detector and equipped with an HP-1MS capillary column (30.0 m × 0.25 mm × 0.25 μm; 1% phenyl methyl siloxane). The analysis was performed under the following conditions: injection temperature of 280 °C, spitless injection mode with 1 μL injection volume, and helium carrier gas at a constant flow rate of 1.5 mL/min. The oven temperature gradient was programmed as follows: 60 °C held for 1 min, 60-130 °C at 50 °C/min, 130-160 °C at 2 °C/min, 160 °C held for 5 minutes, 160-170 °C at 2 °C/min, 170 °C held for 10 minutes, 170-175 °C at 2 °C/min, 175 °C held for 10 minutes, and finally 175-280 °C at 40 °C/min, 280 °C held for 3 min.

Derivatized monosaccharide standards were first run individually to determine retention time and validate mass for each standard utilized. Mixtures of derivatized monosaccharide standards were also run in batch to ensure the temperature gradient program efficiently and clearly separates each monosaccharide species. Derivatized experimental samples from sponge or related standards were run following the finalized gradient program; all peaks corresponding to monosaccharides were integrated and summed to provide the total monosaccharide amount present and detectable, while monosaccharide-specific peaks (as determined from our standards) were integrated and compared to the total peak integration to provide a relative percent (%) composition for each monosaccharide in the polysaccharide.

#### NMR Spectroscopy

Fucoidan, GC-1 and GC-2 (5 mg each) were lyophilized three times from 500 μL of D_2_O (Cambridge Isotope Laboratories, Inc.) and dissolved in 500 μL of D_2_O 15 minutes before measurement. Spectra were recorded at 298 K on a Bruker Avance III HD 850 MHz spectrometer equipped with a TCI cryoprobe. ^1^H spectra and ^1^H-^13^C HSQC spectra (hsqcctetgpsp) were collected, and ^13^C chemical shifts were referenced indirectly to DSS. Spectra were analyzed using MestReNova.

### Genetic Analyses

#### Genome assembly and candidate gene search

Paired-end Illumina reads (2 × 100 bp, TruSeq PCR-free; 67.8 million pairs, 13.6 Gb) from a *G. conulosa* specimen from Oʻahu (SRA SRR28167757) were assembled with MEGAHIT v1.2.9 (k-mer list 21,33,55,77,99; minimum contig length 500 bp).^72^ The assembly comprised 127,795 contigs (187.9 Mb; N50 1,862 bp). The mitochondrial genome recovered from a 4-million-pair subassembly (circular, 18,679 bp, 65.8% AT) matched the published mitogenome (PP464273). Query proteins (41 reviewed UniProtKB/Swiss-Prot entries from *Homo sapiens* and *Arabidopsis thaliana*, covering glycosyltransferase, sulfotransferase, nucleotide-sugar and PAPS pathway enzymes) were searched against the contigs with tblastn (BLAST+ 2.17.0; E < 10^-5^, relaxed to E < 10^-2^ for families with no hits) and with miniprot 0.18 for spliced protein-to-genome alignment.^73, 74^ Each contig was assigned to the query with the highest summed bitscore. Contigs were classified as sponge-derived if the miniprot alignment contained introns, or if MEGAHIT k-mer coverage was ≥15 and GC content ≤37.5% (sponge contigs: ∼32–37% GC, coverage ∼20–45). Contigs with coverage <15 and GC ≥38% were classed as likely bacterial or phage. Kraken2 2.17.2 (standard 8 GB database) was used as a supporting check only.^75^ These are first-pass homology results without phylogenetic analysis; genes are reported as candidate homologs, and absences are provisional given the fragmented assembly.

